# A Central Serotonergic Circuit Gates Social Auditory Integration and Promotes Social Behavior

**DOI:** 10.64898/2026.12.08.772331

**Authors:** Chong-Jing Shi, Xue-Qing Fan, Shu-Jie Zhou, Di Han, Meng-Ting Yu, Lin Chen, Hua-Si Zhao, Jia-Qiang Sun, Jing-Wu Sun, Zheng-Quan Tang

**Affiliations:** School of Life Sciences and Medical Engineering, Anhui University, Hefei 230601, China; Key Laboratory of Human Microenvironment and Precision Medicine of Anhui Higher Education Institutes, Anhui University, Hefei 230601, China; Division of Life Sciences and Medicine, University of Science and Technology of China, Hefei 230027, China; Department of Respiratory & Critical Care Medicine, The first Affiliated Hospital of Zhengzhou University, Zhengzhou 450052, Henan, China; Department of Otolaryngology Head and Neck Surgery, The First Affiliated Hospital of USTC, Division of Life Sciences and Medicine, University of Science and Technology of China, Hefei 230001, Anhui, China

**Author notes:** Corresponding authors at: E-mail address, **or**. Equally contributed to the work (Chong-Jing Shi, Xue-Qing Fan).

**Keywords:** serotonin, social interaction, auditory processing, dorsal raphe nucleus, inferior colliculus, sensory integration, social deficits

## Abstract

Serotonin (5-hydroxytryptamine, 5-HT) is a key neuromodulator of social sensory processing, and its dysfunction is linked to social deficits. The dense serotonergic projection from the dorsal raphe nucleus (DRN) to the inferior colliculus (IC), an auditory hub responsive to social vocalizations, may integrate social cues with hearing, yet its circuit role is unclear. Using circuit-specific tools and fiber photometry in mice, we examined whether DRN→IC serotonergic (5-HT^DRN→IC^) neurons gate social auditory processing. 5-HT release in the IC and 5-HT^DRN→IC^ neurons were dynamically activated during social encounters. Chemogenetic inhibition, but not activation, of this circuit impaired social preference and novelty recognition and reduced socially evoked IC neural responses. Dysregulation of this circuit also accompanied social impairment in an auditory deprivation model. These findings show that midbrain serotonergic signaling gates socially relevant auditory processing to promote normal social behavior, identifying a circuit-level target for sensory-linked social deficits.

## Introduction

In both humans and animals, the ability to navigate complex social environments relies on the dynamic integration of multisensory cues (Li et al., 2025; Mao and Gu, 2025; Oren-Suissa and Shirangi, 2025; Zorab et al., 2025). Neural circuits are specialized to transform these auditory, visual, and olfactory signals into appropriate social responses (Li et al., 2025; Oren-Suissa and Shirangi, 2025). Rather than being fixed, this transformation is adaptively modulated by an organism’s internal physiology and social context (Lm and Ic, 2011; Petersen and Hurley, 2017). This state- and context-dependent plasticity is principally mediated by neuromodulatory systems (e.g., 5-HT, dopamine, oxytocin), which broadcast chemical signals to dynamically reconfigure circuit properties, thereby fine-tuning social perception and behavioral output (Petersen and Hurley, 2017; Tang and Trussell, 2017; Christoffel et al., 2021; Froemke and Young, 2021; J et al., 2021; Wei et al., 2025; Zorab et al., 2025; Mun et al., 2026). 5-HT, a key neuromodulator originating from the raphe nuclei, critically modulates both sensory processing and social behavior (Sizemore et al., 2020; Zorab et al., 2025). Furthermore, its dysfunction is implicated in deficits associated with sensory dysfunction and social deficits (Luo et al., 2017; Walsh et al., 2018; Pomrenze et al., 2022). Within sensory systems, particularly the central auditory pathway, 5-HT release is both state- and context-dependent, demonstrating a strong correlation with periods of social interaction (Lm and Ic, 2011; Petersen and Hurley, 2017; Sizemore et al., 2020). However, the specific circuit mechanisms through which 5-HTergic signaling in sensory systems functionally couples sensory perception to social behavior remain to be elucidated.

The inferior colliculus (IC) is a central midbrain hub for auditory processing, including the analysis of species-specific and social vocalizations (Holmstrom et al., 2007; Suta et al., 2008; Woolley and Portfors, 2013; Keesom and Hurley, 2016; Petersen and Hurley, 2017; Lawlor et al., 2025). It receives dense 5-HTergic inputs primarily from the dorsal raphe nucleus (DRN), a conserved pathway across vertebrates (A and H, 1991; Hurley and Thompson, 2001; Zeng et al., 2007; Papesh and Hurley, 2012; Petersen et al., 2020). Consistent with anatomical evidence, *in vivo* voltammetry in behaving mice shows that extracellular 5-HT levels in the IC increase in a context-dependent manner, rising rapidly during mild stress and more gradually during social interaction, with no observed differences between sexes (Hall et al., 2010, 2011; Hanson and Hurley, 2014; Keesom and Hurley, 2016, 2020). *In vivo* electrophysiology studies further suggest that 5-HT release in IC neurons temporally respond to vocal signals (Gentile Polese et al., 2021). In line with a role in real-time auditory filtering, elevating 5-HT levels, either systemically via 5-HTP or locally in the IC via fenfluramine, selectively alters vocal production and social investigation, while leaving non-social behaviors such as digging and grooming unaffected (Ke and Lm, 2024). Together, these previous findings show that 5-HT modulates neuronal responses in the IC to vocal signals, and suggest that 5-HT in the IC as a key neuromodulator that adapts auditory processing to meet social demands. However, critical questions remain regarding the functional organization of this 5-HTergic pathway: How is 5-HT release in the IC temporally coordinated with social interactions? Is this modulation driven by a dedicated, behaviorally engaged DRN→IC circuit? How does such a pathway functionally link auditory perception to social behavior? We therefore propose that the 5-HT^DRN→IC^ circuit serves as an ideal model for investigating how neuromodulatory signaling dynamically integrates sensory cues to guide adaptive social behavior.

Here, we test the hypothesis that the dedicated 5-HT^DRN→IC^ circuit is recruited during social interaction, where it adaptively modulates neural response to vocalization to promote social behavior. Using viral-genetic tools in mice, we first anatomically define the subpopulations of DRN 5-HTergic neurons that project to the IC. We then monitor, in real time and during live social interaction, 5-HT release in the IC and the activity of 5-HT^DRN→IC^ circuit using fiber photometry with the GRAB-5-HT sensor (5-HT3.0) in the IC and a genetically encoded calcium indicator (GCaMP6f) in 5-HT^DRN→IC^ neurons, respectively. To establish causality, we chemogenetically manipulate this pathway and assess its necessity for social preference and auditory-guided social responses using three-chamber test. Finally, we examine how acute hearing loss alters circuit dynamics and social engagement. Together, these experiments aim to establish a causal role for the 5-HT^DRN→IC^ circuit in gating socially relevant auditory integration, providing new insights into how neuromodulatory systems dynamically tune sensory processing to support adaptive social behavior, a mechanism with potential relevance to social deficits associated with sensory impairment.

## Results

### Defining connections of 5-HT^DRN→IC^ circuit in mice using viral-genetic approaches

The IC receives dense 5-HTergic innervation across species, as established in rats, mice and guinea pigs using traditional neuroanatomical tracers and immunohistochemistry (Parent et al., 1981; Steinbusch, 1981; Thompson et al., 1995). This input originates predominantly in the dorsal raphe nucleus (DRN), with a minor contribution from the median raphe nucleus (A and H, 1991; Thompson et al., 1995; Am and Gc, 2001). The DRN comprises several anatomically and functionally distinct subregions, including rostral, dorsal, ventral, ventrolateral, interfascicular, and caudal parts (Ren et al., 2018), raising the question of which specific subpopulations project to the IC in mice. To map these inputs with higher resolution and sensitivity, we turned to viral-genetic tracing strategies, which robustly label entire axonal arbors, including fine, sparse terminals often missed by conventional methods (X et al., 2020), thereby allowing precise identification of these 5-HTergic neurons that innervate the IC.

To confirm the 5-HT^DRN→IC^ circuit using classical neuroanatomical tracers (Petersen et al., 2020), we stereotaxically injected the retrograde adeno-associated virus rAAV(retro)-EF1α-DIO-EGFP bilaterally into the IC of Pet1-Cre mice (Fig 1). In this transgenic line, Cre recombinase is selectively expressed in raphe 5-HTergic neurons (Scott et al., 2005), enabling efficient retrograde labeling of IC-projecting DRN 5-HTergic neurons. Two weeks after the viral injection, EGFP-labeled axonal fibers were visible in the IC, and neurons retrogradely labeled with EGFP were observed in the DRN (Figs 1B and 1C). The majority of these EGFP^+^ neurons were also labeled for Tph2 (90.85%; Fig 1C and 1D), the rate-limiting enzyme in 5-HT biosynthesis, confirming that they are 5-HTergic. EGFP⁺/Tph2⁺ dual-labeled neurons constituted 44.7% of all Tph2⁺ neurons within the DRN (Fig 1E), indicating that the projection to the IC originates from a specific subpopulation of 5-HTergic neurons. These retrogradely labeled, double-positive (EGFP⁺/Tph2⁺) neurons projecting to the IC were predominantly distributed in the dorsal DRN (DRv) and the ventrolateral DRN (DRvl), with a smaller proportion in the ventral DRN (DRv), and caudal DRN (DRc) subregions (Fig 1F). Therefore, these two subregions accounted for the majority of 5-HTergic DRN→IC projection neurons, with DRd comprising 52.66% and DRvl comprising 42.03% of the total. The remaining projections were distributed among the DRv (3.06%), and DRc (2.25%) (Fig 1F). No double-labeled neurons were observed in other raphe nuclei, confirming that the IC receives 5-HTergic input predominantly from these specific DRN subregions. To anatomically confirm the DRN→IC 5-HTergic projection, we performed anterograde tracing by injecting rAAV2/9-EF1α-DIO-EGFP into the DRN of Pet1-Cre mice. EGFP-labeled axonal fibers were densely observed throughout all three subdivisions of the IC, central nucleus, dorsal cortex, and external cortex, confirming a robust projection (Fig 1H). Immunostaining for Tph2 further revealed that 97.72% of EGFP-expressing neurons in the DRN were 5-HTergic (Fig 1I and 1J). Together, these data establish that the IC receives direct and widespread innervation from specific subpopulations of DRN 5-HTergic neurons.

**Figure 1.**
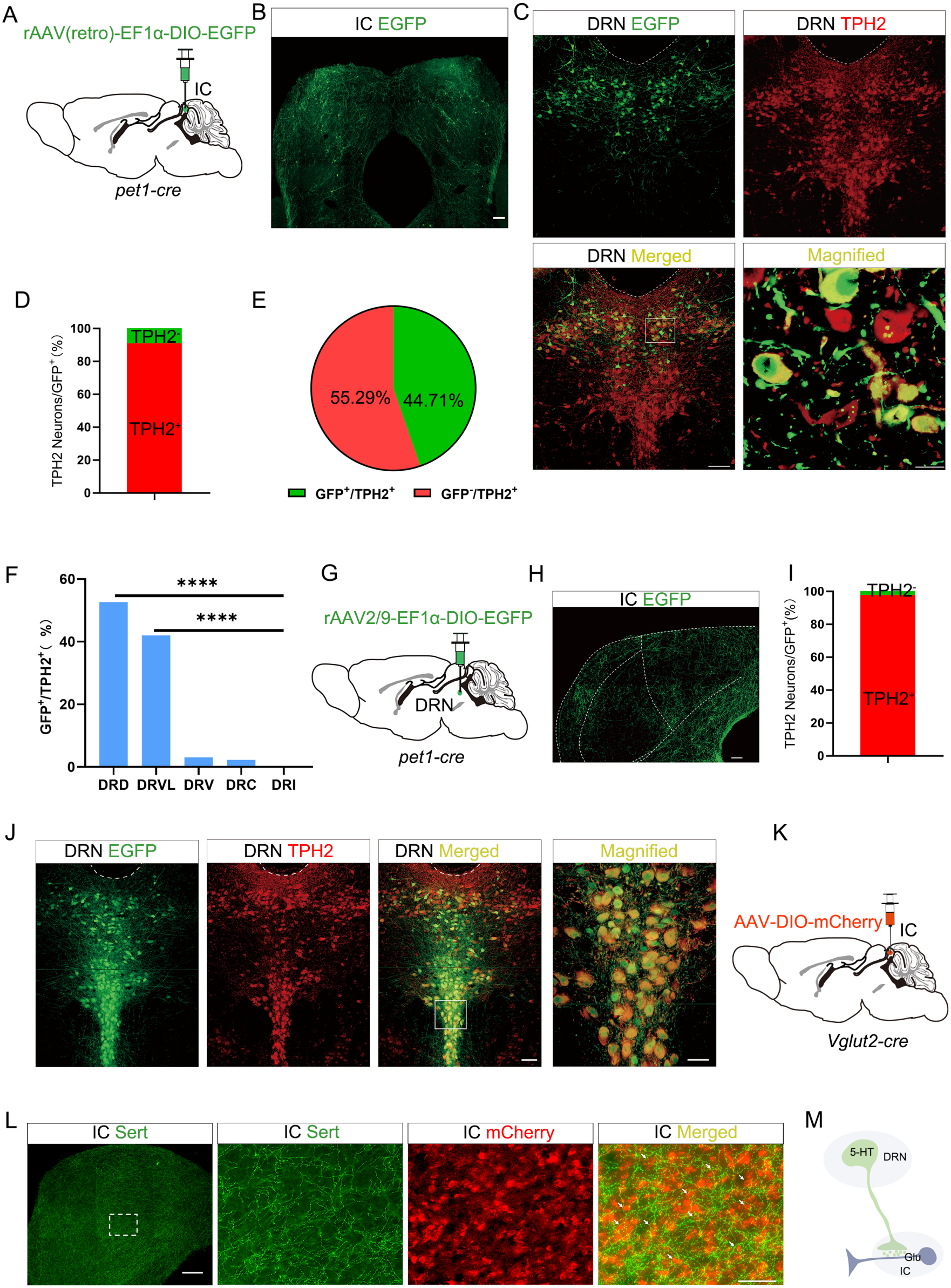
Mapping the 5-HT^DRN→IC^ circuit using circuit-specific tools in mice. (A) Schematic of retrograde viral tracing from the IC of Pet1-Cre mice. (B) Representative image of EGFP expression in the IC following retrograde tracing (scale bar: 10 μm). (C) Immunohistochemistry in the DRN showing retrogradely labeled EGFP⁺ neurons (green), Tph2⁺ 5-HTergic neurons (red), and their colocalization (yellow). Left: low magnification (scale bar: 100 µm). Right: magnified view of the boxed region (scale bar: 10 µm). (D) Quantification showing that 90.85% of retrogradely labeled neurons in the DRN are Tph2⁺. (E) 44.71% of Tph2⁺ neurons in the DRN were retrogradely labeled from the IC. (F) Distribution of retrogradely labeled Tph2⁺ neurons across DRN subregions, with the highest density observed in the dorsal (DRd) and ventrolateral (DRvl) subnuclei. (G) Schematic of anterograde viral tracing from the DRN. (H) Representative image of EGFP⁺ axon terminals in the IC following anterograde tracing (scale bar: 200 µm). (I) 97.72% of anterogradely labeled neurons in the DRN are Tph2⁺. (J) Immunohistochemical verification in the DRN showing EGFP⁺ projection neurons (green), Tph2⁺ labeling (red), and colocalization (yellow). Low magnification (scale bar: 100 µm) and magnified inset (scale bar: 10 µm). (K) Schematic of intersectional viral strategy in Vglut2-Cre mice to label 5-HTergic terminals in the IC. (L) Immunostaining in the IC showing 5-HT transporter (SERT, left; scale bar: 200 µm) and high-magnification view (right) of SERT (red), anterogradely labeled terminals (green), and their overlap (yellow; scale bar: 50 µm). (M) Schematic of the DRN→IC serotonergic projection.

To validate the specificity of the 5-HT^DRN→IC^ circuit using an independent anatomical approach, we performed retrograde tracing with CTB-488 (Fig S1A). Following bilateral stereotaxic injection of CTB-488 into the IC, we conducted immunofluorescence staining for Tph2 to identify 5-HTergic neurons (Fig S1A to S1C). CTB-labeled neurons were observed in several DRN subregions, including DRd, DRvl, DRv, DRc, and DRi (Fig S1D to S1G), and the majority of these CTB⁺ neurons co-expressed Tph2. These results are consistent with our viral-genetic tracing data (Fig 1), confirming that the IC receives direct serotonergic input from specific subpopulations within the DRN.

In order to determine if 5-HTergic fibers terminate near glutamatergic IC neurons, we injected the Cre-dependent virus AAV-DIO-mCherry into the IC of Vglut2-Cre mice and conducted immunostaining for SERT. We observed that mCherry-labeled glutamatergic neurons were indeed surrounded by SERT^+^ fibers and varicosities (Fig 1K). Our results revealed that 5-HTergic fibers synapse onto glutamatergic neurons in the IC, which likely represent the principal cell population in the IC (Fig 1L). Together, our viral-genetic tracing results demonstrate that 5-HTergic innervation of the IC originates primarily from the DRd and DRvl subregions of the DRN (Fig 1M).

### The activity of 5-HT^DRN→IC^ circuit tracks real-time social engagement in mice

5-HTergic neurons in the DRN are well established to be engaged during social behavior.(Hall et al., 2011; Luo et al., 2017 p.5-; Ren et al., 2018; Walsh et al., 2018; Li et al., 2021; Pomrenze et al., 2022; Zorab et al., 2025) *In vivo* voltammetry demonstrates a context-dependent increase in extracellular 5-HT within the IC, characterized by a gradual rise during social interaction without observed sex differences (Hall et al., 2010, 2011; Hanson and Hurley, 2014; Keesom and Hurley, 2016, 2020). These findings indicate that 5-HT release in the IC is dynamically modulated during social behavior. However, the precise temporal coordination of this release with ongoing social interactions remains unknown. To address this gap, we employed the recently developed GPCR-based 5-HT sensor GRAB-5-HT, which provides high sensitivity and spatiotemporal resolution for monitoring extracellular 5-HT *in vivo* (Deng et al., 2024), enabling real-time, cell-type-specific measurement of 5-HT dynamics on behaviorally relevant timescales. We expressed GRAB-5-HT unilaterally in the IC via viral injection and used fiber photometry to record fluorescence changes during social interaction. This approach allowed us to compare 5-HT signals during active social investigation, in both male-female and male-male encounters, against quiet baseline periods, thereby examining how 5-HT release is temporally coordinated with ongoing social behavior.

We unilaterally injected the optimized GRAB-5-HT sensor (rAAV-hSyn-5HT3.0-WPRE-hGh-polyA) or a control virus (rAAV-hSyn-EGFP) into the IC of C57BL/6 mice and implanted an optic fiber above the injection site (Fig 2A). Following behavioral testing, immunofluorescence analysis confirmed the expression of either 5-HTsensor 3.0 or EGFP alone within the IC (Fig 2B). Coronal sections verified the viral injection site and location of the optical fiber tract in the IC. This configuration enabled fiber photometry recordings of 5-HT dynamics within the IC during both male-male and male-female social interactions (Fig 2A to 2C). We then compared 5-HT signals under quiet baseline periods (with a novel stimulus animal present) (Fig 2D) and during active social investigation (Fig 2E to 2J), allowing us to explore how 5-HT release relates to moment-to-moment social engagement. As expected, introducing a novel male or female mouse into the home cage elicited a robust increase in 5-HT signals within the IC, measured using the GRAB-5-HT sensor (Fig 2D). Further analysis showed that the fluorescence signal of 5-HT3.0 within the IC consistently and positively correlated with active social interactions, such as approaching and investigating in both sexes (Fig 2E to 2J). Fluorescence signals in the IC reliably increased during social approaching, and consistently decreased before the animal withdrew from the interaction when traces were aligned to the end of social investigation bouts (Fig 2E to 2J).

**Figure 2.**
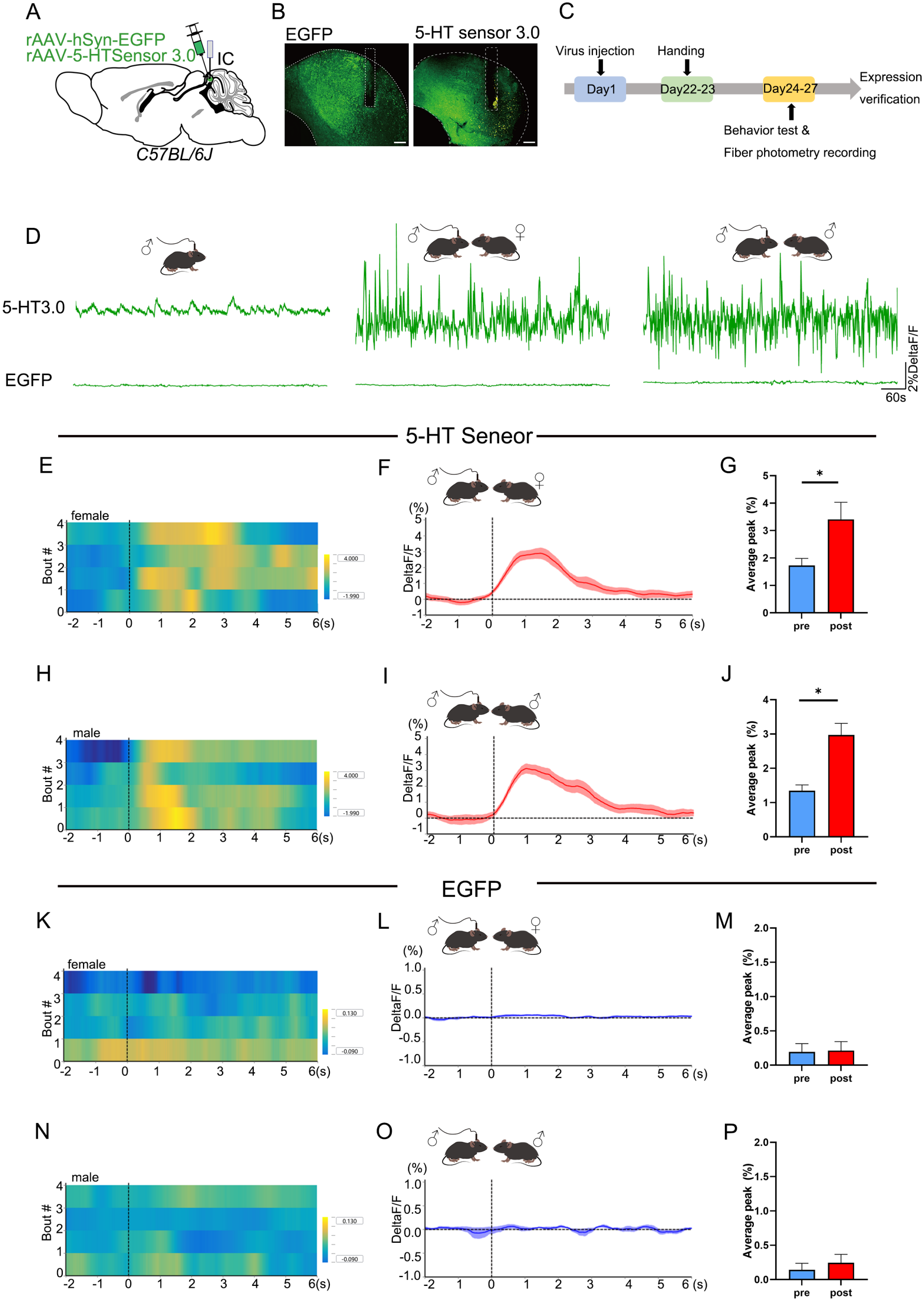
Real-time dynamics of 5-HT release in the IC during social interaction measured by fiber photometry. (A) Schematic of virus injection for the GRAB-5-HT sensor and EGFP control in the IC. (B) Histological verification of GRAB-5-HT sensor expression in the IC (scale bar: 200 µm). (C) Experimental timeline of viral injection and fiber photometry recordings. (D) Representative fluorescence traces from GRAB-5-HT sensor (top) and EGFP control (bottom) fiber photometry recordings in the IC of a male mouse during three conditions: alone (left), interacting with a female (middle), and interacting with another male (right). (E-F) Representative heatmap and peri-event plot of ΔF/F signals aligned to the onset of male-female social investigation bouts (red line: mean across 4-6 bouts; shaded region: SEM). (G) Quantification of average peak ΔF/F changes before versus during male-female interaction. (H-J) As in (E-G), for male-male interactions. Statistics: female interaction, *n* = 5, paired *t*-test, t(4) = 2.931, *P* = 0.043; male interaction, t(4) = 3.340, *P* = 0.029. K-P) Control recordings from EGFP-injected mice, presented in the same format as (E-J). Statistics: female interaction, n = 5, t(4) = 1.567, *P* = 0.192; male interaction, t(4) = 1.563, *P* = 0.193. Data are presented as mean ± SEM. \**P* < 0.05

In contrast, no detectable change in fluorescence signal was observed in mice expressing EGFP alone in the IC during social interactions (Fig 2K to 2P). Together, these results indicate that 5-HT release in the IC is dynamically linked to active social engagement in mice.

To further assess the neural activity of 5-HT^DRN→IC^ neurons in mice during social behaviors, we expressed the genetically encoded calcium indicator GCaMP6f in 5-HT^DRN→IC^ neurons and performed fiber photometry recording in DRN of freely moving mice (Chen et al., 2013). To selectively monitor activity in the 5-HT^DRN→IC^ circuit, we used a dual-virus intersectional strategy. In Pet1-Cre mice, we first injected the retrograde virus rAAV(retro)-DIO-FLP bilaterally into the IC to deliver FLP recombinase retrogradely to DRN neurons projecting to the IC, and followed by injections of either rAAV-fDIO-GCaMP6f-EGFP or the control virus rAAV-fDIO-EGFP into the DRN, thereby restricting GCaMP6f expression in 5-HT^DRN→IC^ neurons (Fig 3A and 3B). One week after viral injection, an optic fiber was implanted above the DRN to monitor the activity of 5-HT^DRN→IC^ population *in vivo* during social interaction (Fig 3B).(Allen et al., 2017; Ren et al., 2018) Post-hoc histological analysis confirmed the selective expression of GCaMP6f in 5-HT^DRN→IC^ neurons (Fig 3B). Consistent with elevated 5-HT release in the IC, the activity of 5-HT^DRN→IC^ neurons increased significantly during approaching in mice of both sexes (Fig 3E to 3J). In control mice expressing EGFP in the 5-HT^DRN→IC^ circuit, no significant changes in fluorescence signals were observed during social interaction (Fig 3K to 3P), confirming that the GCaMP6f signals reliably reflected neuronal activity. The results demonstrated that the 5-HT^DRN→IC^ neural circuit is involved in social behavior.

**Figure 3.**
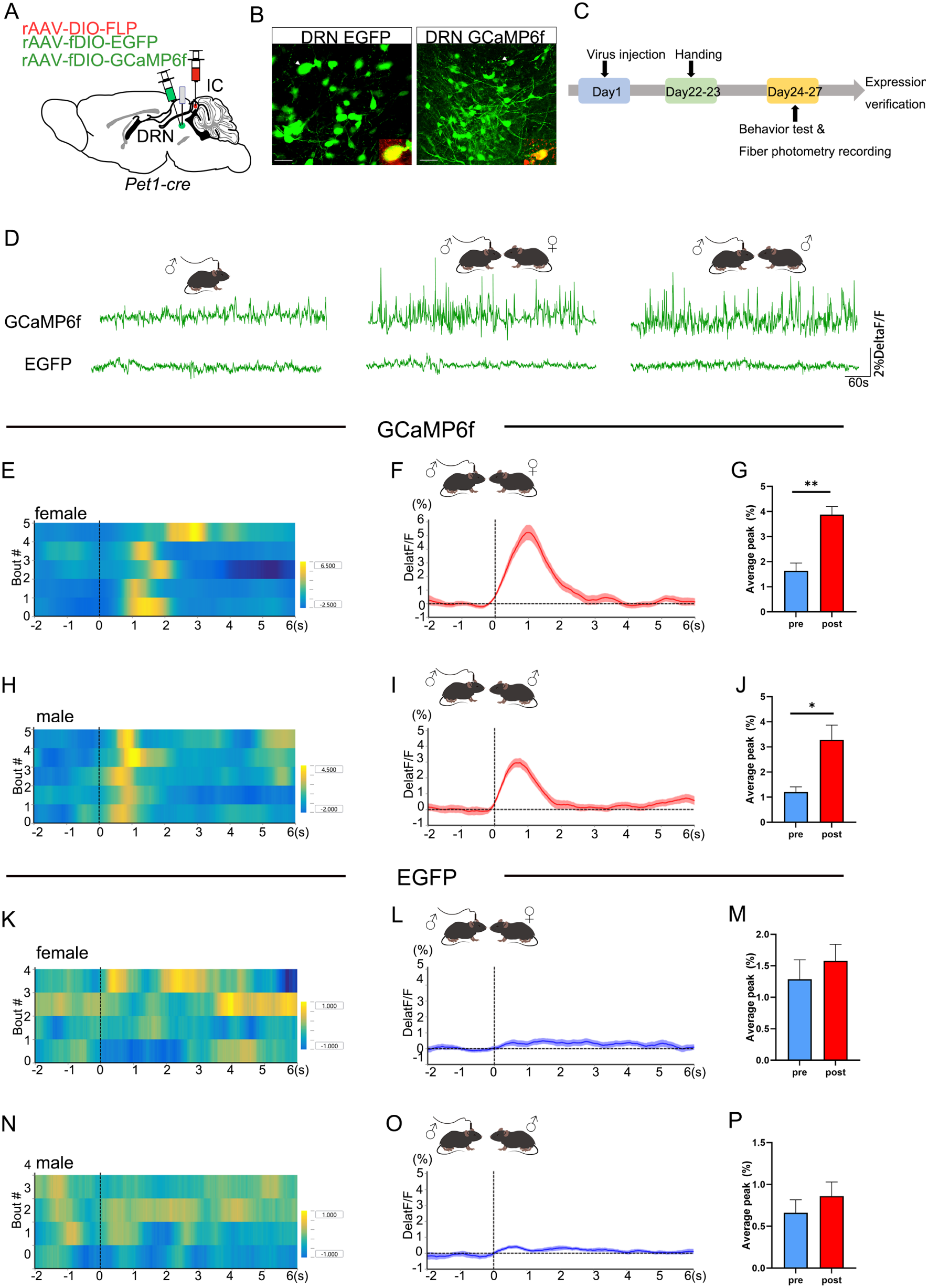
*In vivo* calcium dynamics of 5-HT^DRN→IC^ neurons during social interaction measured by fiber photometry. (A) Schematic of viral targeting and fiber placement for photometry in the DRN. (B) Histological verification showing GCaMP6f expression (green) and colocalization with TPH2 (red) in the DRN. Main panel scale bar: 100 µm; inset shows higher magnification of the boxed region. (C) Experimental timeline for viral injection and fiber photometry recordings. (D) Representative ΔF/F trace of GCaMP6f fluorescence in 5-HT^DRN→IC^ neurons during a male-female social interaction. (E-F) Heatmap and peri-event plot of GCaMP6f signals aligned to the onset of male-female social investigation bouts (red line: mean across 4-6 bouts; shaded region: SEM). (G) Quantification of peak ΔF/F changes before versus during male-female interaction. (H-J) Same as (D-G) for male-male social interaction. Statistics: *n* = 6; female interaction: t(5) = 6.561, *P* = 0.0012; male interaction: t(5) = 3.119, *P* = 0.0263. (K-P) Control recordings from EGFP-expressing mice, presented in the same format. Statistics: *n* = 5; female interaction: t(4) = 1.247, *P* = 0.281; male interaction: t(4) = 2.697, *P* = 0.0543. Data are presented as mean ± SEM. \**P* < 0.05, \*\**P* < 0.01.

Collectively, both 5-HT release in the IC and activity of the 5-HT^DRN→IC^ neuronal pathway is significantly elevated during social behavior in mice, indicating that this circuit actively modulates social engagement.

### Chemogenetic inhibition of 5-HT^DRN→IC^ circuit impairs social behavior in mice

Our observation implicates the crucial role of 5-HT^DRN→IC^ circuit in the modulation of social behavior. To test whether DRN-derived 5-HT release in the IC is necessary for social behavior, we took advantage of a dual virus chemogenetic approach to selectively silence the 5-HT^DRN→IC^ circuit and evaluated its impact on social activity in mice. The inhibitory DREADD hM4Di (a Gi/o-coupled DREADD) has been shown to effectively silence 5-HTergic circuits in behaving animals (Li et al., 2021; Belmer et al., 2022).

To achieve selective inhibition of 5-HT^DRN→IC^ circuit *in vivo*, we bilaterally injected the retrograde-tracing virus rAAV(retro)-DIO-FLP into the IC of Pet1-Cre mice, subsequently injected either rAAV-fDIO-hM4D(Gi)-EGFP or the control virus rAAV-fDIO-EGFP into the DRN (Fig 4A). This approach restricted hM4D(Gi) expression onto 5-HT^DRN→IC^ neurons. Immunohistochemical analysis verified the efficiency and selectivity of hM4D(Gi)-EGFP expression in 5-HT^DRN→IC^ neurons (Fig 4B). Tph2⁺/hM4D(Gi)-EGFP⁺ neurons were observed in the DRN (Fig 4B), confirming selective targeting of the IC-projecting 5-HTergic subpopulation identified in our earlier anatomical tracing (Fig 1).

**Figure 4.**
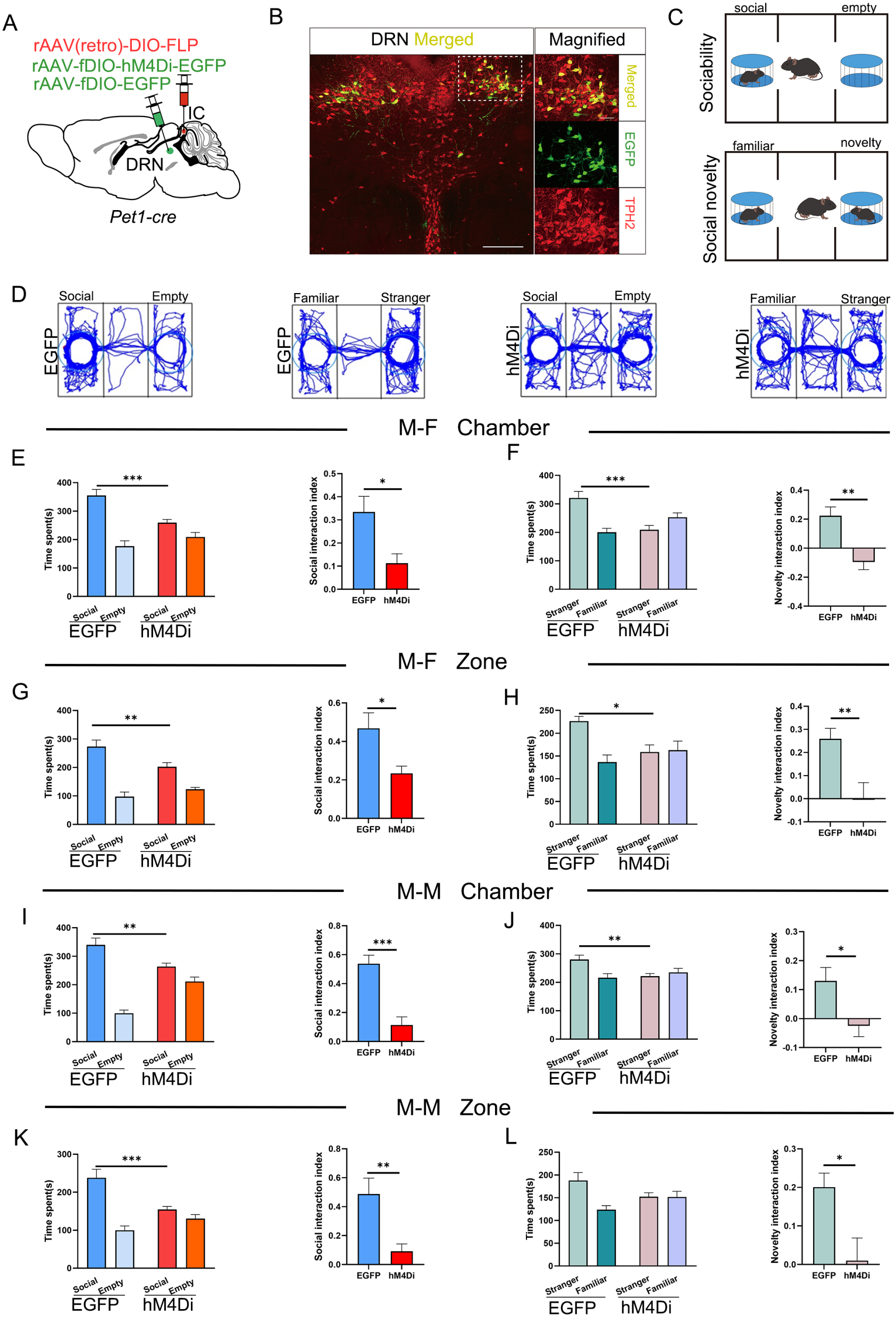
Chemogenetic inhibition of the 5-HT^DRN→IC^ circuit impairs social preference and novelty preference. (A) Schematic of the intersectional viral strategy for cell-type- and projection-specific expression of the inhibitory DREADD hM4Di in 5-HT^DRN→IC^ neurons projecting to the IC. (B) Histological verification showing colocalization of the virus (green) with TPH2 (red) in the DRN. Main panel scale bar: 200 µm; inset shows magnified view of the boxed area (scale bar: 50 µm). (C) Schematic of the three-chamber social assay. A subject mouse is placed in the center and can freely explore a chamber containing a novel conspecific (S1) or an empty chamber (E). (D) Representative heatmaps of locomotion during the sociability test for an EGFP control mouse (left) and an hM4Di-expressing mouse (right). (E) Quantification of time spent in each chamber during the sociability test (female stimulus). hM4Di mice spent significantly less time in the social chamber. Two-way ANOVA with Bonferroni’s post hoc: group, F(1,15) = 7.259, *P* = 0.0166; chamber, F(1,15) = 30.67, *P* < 0.0001; interaction, F(1,15) = 9.652, *P* = 0.0072. The social interaction index was also reduced (unpaired *t*-test, *P* = 0.01 16). (F) Quantification for the social novelty test (novel vs. familiar female). hM4Di mice showed impaired novelty preference. Two-way ANOVA with Tukey’s post hoc: group, F(1,15) = 5.044, *P* = 0.0402; chamber, F(1,15) = 3.509, *P* = 0.0807; interaction, F(1,15) = 16.21, *P* = 0.0011. The novelty interaction index was reduced (unpaired *t*-test, *P* = 0.0012). (G-H) Same analyses as (E, F) but quantifying time spent within an 8 cm zone directly surrounding the stimulus cage. (I-L) Parallel experiments using male stimulus mice, presented in the same format as (E-H). Inhibition of the 5-HT^DRN→IC^ circuit similarly reduced social preference and investigation toward male conspecifics. All data are mean ± SEM. \**P* < 0.05, \*\**P* < 0.01, \*\*\**P* < 0.001. Sample sizes: *n* = 8 (EGFP), *n* = 9 (hM4Di).

To assess social motivation and novelty discrimination, we employed the three-chamber social interaction test (Fig 4C), which exploits the natural tendency of mice to seek out and investigate novel conspecifics (J et al., 2021). This paradigm allowed us to measure sociability and preference for social novelty in both opposite-sex and same-sex pairings. Pet1-Cre mice expressing hM4D(Gi)-EGFP or EGFP alone received a single intraperitoneal injection of the DREADD ligand clozapine N-oxide (CNO, 1 mg/kg), and were then assessed in the three-chamber social test to determine whether chemogenetically silencing the 5-HT^DRN→IC^ circuit affects sociability or social novelty preference in mice of both sexes (Fig 4C to 4D). During sociability tests, the control male mice expressing EGFP exhibited a strong preference for the social chamber (containing either a female or male conspecific) over the empty chamber, spending the majority of their time in the social chamber and zone (Fig 4D and 4E,4G,4I,4K). Conversely, the mice expressing hM4D(Gi)-EGFP showed a dramatic reduction in sociability, spending significantly less time in the social chamber and interacting less with female or male mice in social chamber and zone (Fig 4D and 4E,4G,4I). This deficit was reflected in a significantly lower social preference index (Fig 4D,4E,4G,4I,4K). During social novelty preference tests, control male mice (EGFP-expressing) displayed a clear preference for novelty, spending significantly more time investigating an unfamiliar conspecific over a familiar one, regardless of sex (Fig 4F,4H,4J,4L). As expected, the mice expressing hM4D(Gi)-EGFP showed a dramatic reduction in social novelty preference, spending significantly less time in the social chamber and interacting less with stranger female or male mice in social chamber and zone (Fig 4F,4H,4J,4L). Similarly, chemogenetic inhibition of the 5-HT^DRN→IC^ circuit impaired social performance in female mice (Fig S2), mirroring results in males (Fig 4). This effect was specific to social behavior, as anxiety-like behavior and locomotion remained unaffected (Fig S3).

Together, these findings demonstrate that chemogenetic inhibition of the 5-HT^DRN→IC^ pathway impairs social motivation and the preference for social novelty.

### Chemogenetic activation of 5-HT^DRN→IC^ circuit does not influence social behaviors in mice

Having established that the 5-HT^DRN→IC^ circuit is necessary for normal sociability, we next asked whether its activation modulates social behavior in mice. To test whether enhancing 5-HT release in the IC influences social interactions, we used an intersectional dual-virus strategy to express the excitatory DREADD hM3D(Gq) specifically in this pathway (Armbruster et al., 2007; Ren et al., 2018; Li et al., 2021; Belmer et al., 2022; Torres Irizarry et al., 2024). In Pet1-Cre mice, we first bilaterally injected the retrograde virus rAAV(retro)-DIO-FLP into the IC and then injected either rAAV-fDIO-hM3D(Gq)-EGFP or the control virus rAAV-fDIO-EGFP into the DRN, restricting hM3D(Gq) expression to 5-HT^DRN→IC^ neurons (Fig 5A). Immunofluorescence analysis confirmed selective expression of hM3D(Gq)-EGFP in DRN 5-HTergic neurons (Fig 5B).

**Figure 5.**
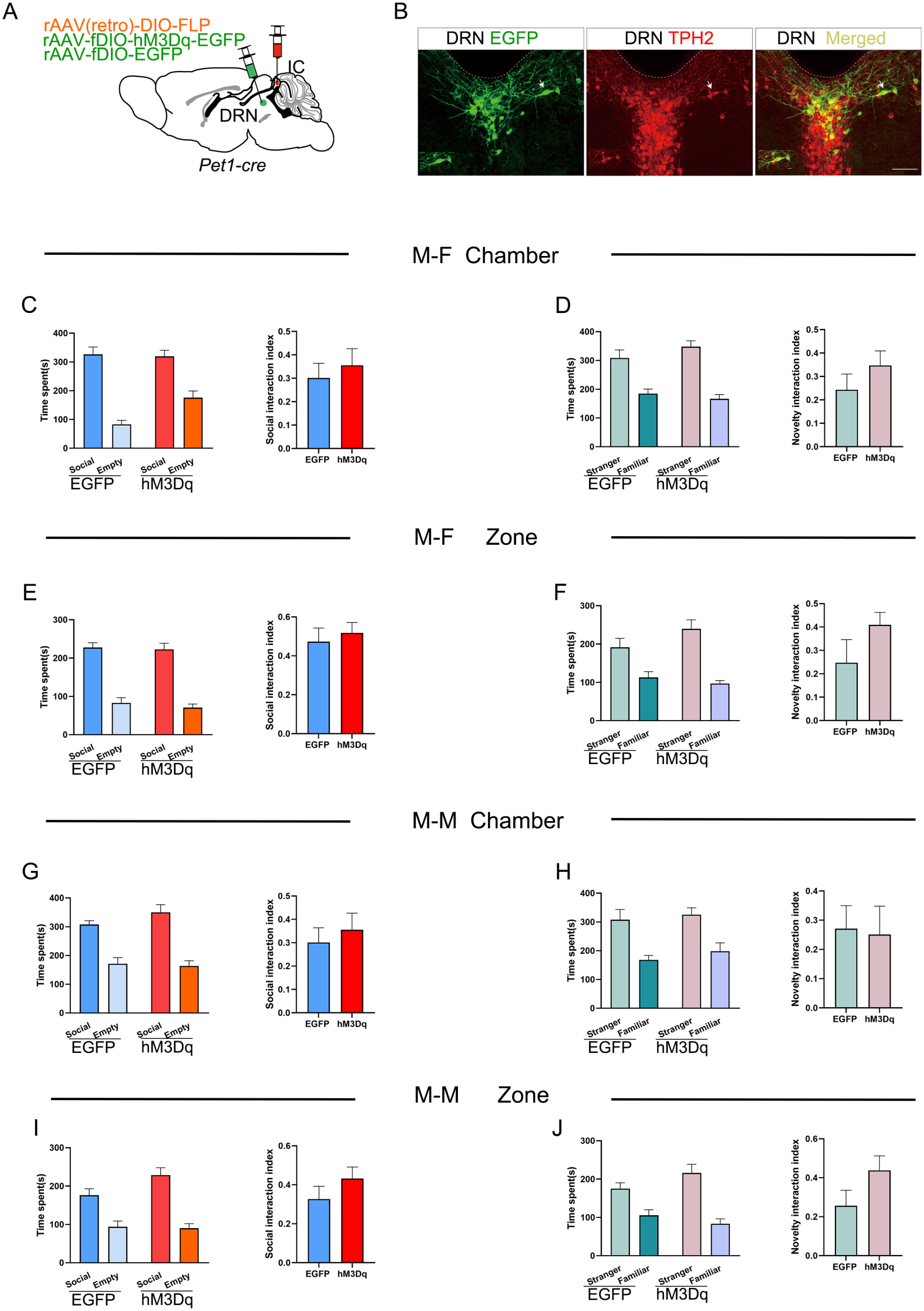
Chemogenetic activation of the 5-HT^DRN→IC^ circuit does not significantly alter social preference or investigation. (A) Schematic of viral strategy for projection-specific expression of the excitatory DREADD hM3Dq in DRN 5-HT neurons that project to the IC. (B) Histological verification showing viral expression (green), TPH2 (red), and their colocalization (yellow) in the DRN. Main panel scale bar: 200 µm; inset shows a magnified neuron (scale bar: 20 µm). C-F) Behavioral results with a female stimulus mouse. (C) Chamber time during the sociability test. Two-way ANOVA: group, F(1,14) = 12.03, *P* = 0.0038; chamber, F(1,14) = 46.18, *P* < 0.0001; interaction, F(1,14) = 3.037, *P* = 0.1033. (D) Chamber time during the social-novelty test. Two-way ANOVA: group, F(1,14) = 0.7689, *P* = 0.3954; chamber, F(1,14) = 35.24, *P* < 0.0001; interaction, F(1,14) = 1.230, *P* = 0.2860. (E-F) Time spent in the 8 cm stimulus zone during the sociability and novelty tests, respectively. Neither test revealed a significant effect of hM3Dq activation on social preference or investigation (all interaction indices, unpaired *t*-tests, *P* > 0.05). (G-J) Parallel experiments with a male stimulus mouse, presented in the same format. Activation of the 5-HT^DRN→IC^ circuit did not alter social preference or investigation toward male conspecifics. All data are mean ± SEM. Sample sizes: EGFP, *n* = 7; hM3Dq, *n* = 9.

Surprisingly, chemogenetic activation of the 5-HT^DRN→IC^ circuit in these mice did not alter performance in sociability or social novelty preference tests. During the sociability test, chemogenetic activation (CNO, 1 mg/kg, i.p.) of the 5-HT^DRN→IC^ circuit in hM3D(Gq)-EGFP-expressing mice did not alter their preference for a chamber containing a conspecific (female or male) over an empty chamber (Fig 5C,5E,5G,5I). Likewise, in the social novelty test, activation of this circuit had no effect on the preference for an unfamiliar versus a familiar mouse (Fig 5D,5F,5H,5J). Together, these manipulations had no effect on baseline sociability. Similarly, chemogenetic activation of the circuit did not alter social behavior in female mice, consistent with our findings in males (Fig S4).

To verify DREADD-based activation of 5-HT neurons, we assessed the expression of c-Fos, an immediate-early gene indicative of *in vivo* neuronal activation, in the DRN using immunostaining following injection of CNO (Fig S5). Pet1-Cre mice expressing either rAAV-fDIO-hM3D(Gq)-EGFP or the control rAAV-fDIO-EGFP received a single i.p. injection of CNO 30 min before perfusion, and coronal brain sections were then processed for c-Fos and viral reporter co-localization. Robust c-Fos immunoreactivity was observed in the DRN of Pet1-Cre mice expressing hM3D(Gq)-EGFP 30 min after CNO injection, confirming functional hM3D(Gq) expression in 5-HT neurons (Fig S5A). In contrast, only minimal c-fos signal was detected in control (EGFP-expressing) mice (Fig S5).

Unlike inhibition, which robustly impaired sociability and novelty preference, chemogenetic activation of 5-HT^DRN→IC^ circuit produced no detectable changes in these social behaviors under the tested conditions.

### Chemogenetic silencing 5-HT^DRN→IC^ circuit reduces socially evoked neuronal activity of IC

The above results led us to hypothesize that 5-HT^DRN→IC^ circuit modulates socially evoked neuronal responses in the IC during social behavior. To test this, we selectively silenced 5-HT^DRN→IC^ circuit using chemogenetics and determined its causal role in shaping these social stimuli-evoked responses. In Pet1-Cre mice, we expressed the inhibitory DREADD hM4D(Gi)-mCherry in 5-HT^DRN→IC^ neurons (Fig 6A). In parallel, we expressed GCaMP6f-EGFP in glutamatergic IC neurons of WT mice and placed an optical fiber in the IC to record population-level calcium dynamics *in vivo* using fiber photometry during social interactions (Fig 6A). This allowed us to compare socially-evoked activity in IC glutamatergic neurons before and after chemogenetic silencing of the 5-HT^DRN→IC^ pathway. Sociability and social novelty behaviors can vary across individuals and groups. To control for this variability, we compared GCaMP6f fluorescence signals before and after CNO injection within the same mice. Post-hoc histology confirmed expression patterns: GCaMP6f was localized to IC neurons, while mCherry was present in DRN somata and in fibers within the IC (Fig 6B and 6C). Coronal sections at the Bregma levels verified the viral injection and expression sites, as well as the placement of the optical fiber track above the IC (Fig 6C). In mice expressing hM4D(Gi)-mCherry in 5-HT^DRN→IC^ circuit and GCaMP6f-EGFP in glutamatergic IC neurons, GCaMP6f fluorescence in the IC consistently tracked active social investigation, such as approaching, in both sexes (Fig 6D to 6N). Fluorescence signals rose during social approach and declined before the animal withdrew from the interaction, as seen when traces were aligned to the end of social investigation bouts. As expected, chemogenetic silencing the 5-HT^DRN→IC^ circuit dramatically attenuated neuronal responses to social stimuli during both male-male and male-female social interactions, as shown by significantly lower GCaMP6f signals following CNO administration (CNO, 1 mg/kg, i.p.) compared to saline control (Fig 6D to 6N). These results indicate that chemogenetic inhibition of the specific 5-HT^DRN→IC^ circuit significantly attenuated this socially-evoked response in IC glutamatergic neurons.

**Figure 6.**
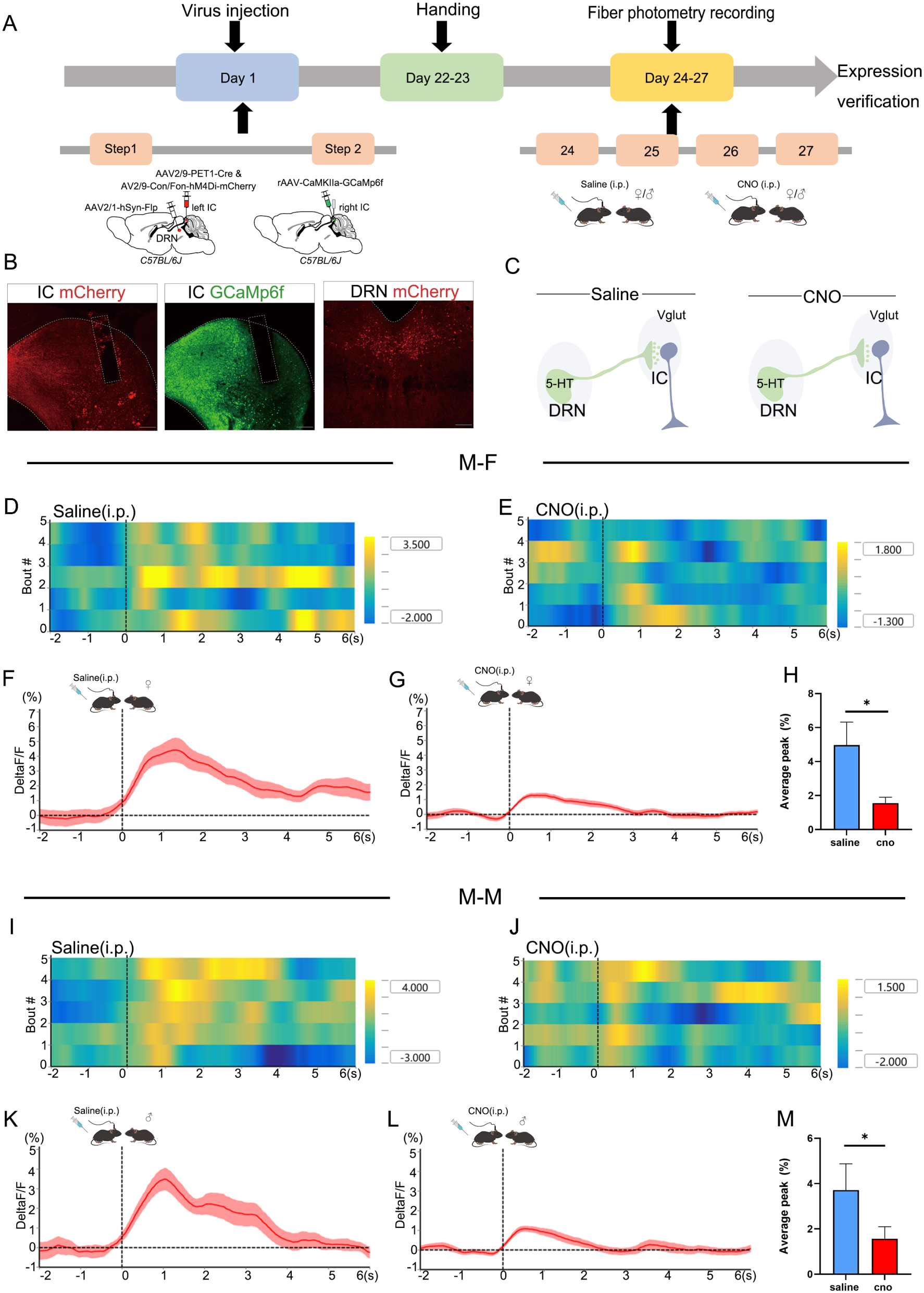
Inhibition of the 5-HT^DRN→IC^ circuit reduces socially-evoked activity in IC glutamatergic neurons. (A) Timeline and schematic of the intersectional viral strategy: an inhibitory DREADD (hM4Di) was expressed in DRN 5-HT neurons projecting to the IC, while GCaMP6f was expressed in IC glutamatergic neurons for population calcium imaging. (B) Histological verification of GCaMP6f expression in the IC (scale bar: 200 µm). (C) Schematic illustrating that chemogenetic inhibition (CNO) reduces 5-HT release from 5-HTergic terminals in the IC compared to the saline control. (D-H) Effect of 5-HT^DRN→IC^ pathway inhibition on socially-evoked calcium dynamics in IC glutamatergic neurons during female social investigation. (D and E) Representative heatmaps of ΔF/F aligned to social investigation onset in saline and CNO conditions. (F-G) Corresponding peri-event traces (mean ± SEM across 4-6 bouts). (H) Quantification of peak ΔF/F; inhibition significantly reduced responses (paired *t*-test: t(4) = 3.210, *P* = 0.0326). (I-M) Same analyses for male-male interaction, showing a similar reduction in IC activity with 5-HT^DRN→IC^ pathway inhibition (paired *t*-test: t(4) = 3.328, *P* = 0.0292). All data are mean ± SEM. \**P* < 0.05.

Our results indicate that DRN-derived 5-HT both innervates and dynamically modulates IC glutamatergic neurons, which are critical for social-auditory processing. Chemogenetic inhibition of this specific 5-HT^DRN→IC^ circuit reduces IC excitability during social interaction, highlighting a specific circuit mechanism that tunes midbrain sensory processing to social context.

### Auditory deprivation disrupts 5-HT^DRN→IC^ circuit activity and social behavior

Given the established roles of both the IC and DRN in social behavior (Petersen and Hurley, 2017), we hypothesized that hearing impairment may disrupt the 5-HT^DRN→IC^ circuit, thereby contributing to the social behavior deficits frequently observed with auditory dysfunction (Yu and Wang, 2021). To test this, we induced acute auditory deprivation via bilaterally plugging the ears and simultaneously monitored activity in the 5-HT^DRN→IC^ pathway using fiber photometry, while assessing social behavior.

We expressed the 5-HT3.0 sensor in the IC via unilateral viral injection and implanted an optic fiber to monitor 5-HT dynamics during social interaction using fiber photometry. Subsequently, acute hearing loss was induced by ear plugging, which significantly increased auditory thresholds as measured by ABR (Fig 7A and 7B). To ensure an accurate assessment, we compared the photometric signal during social behavior before and after hearing deprivation within the same animals, thereby controlling for individual variability. Fiber photometry analysis showed that auditory deprivation significantly decreased 5-HT3.0 fluorescence signal in the IC during social interaction in mice, compared to pre-ear-plugging baseline levels (Fig 7C to 7J). To further investigate whether auditory deprivation affects the activity of 5-HT^DRN→IC^ neurons in mice during social behavior, we performed fiber photometry recording of real-time calcium dynamics in freely moving mice expressing GCaMP6f specifically in 5-HT^DRN→IC^ neurons (Fig 7K to 7R). Consistent with the observed reduction in 5-HT release in the IC, GCaMP6f fluorescence signal was significantly lower after ear-plugging compared to baseline levels before plugging (Fig 7K to 7R). Together, these results demonstrate that auditory deprivation suppresses both 5-HT release in the IC and activity of 5-HT^DRN→IC^ neuron during social interactions.

**Figure 7.**
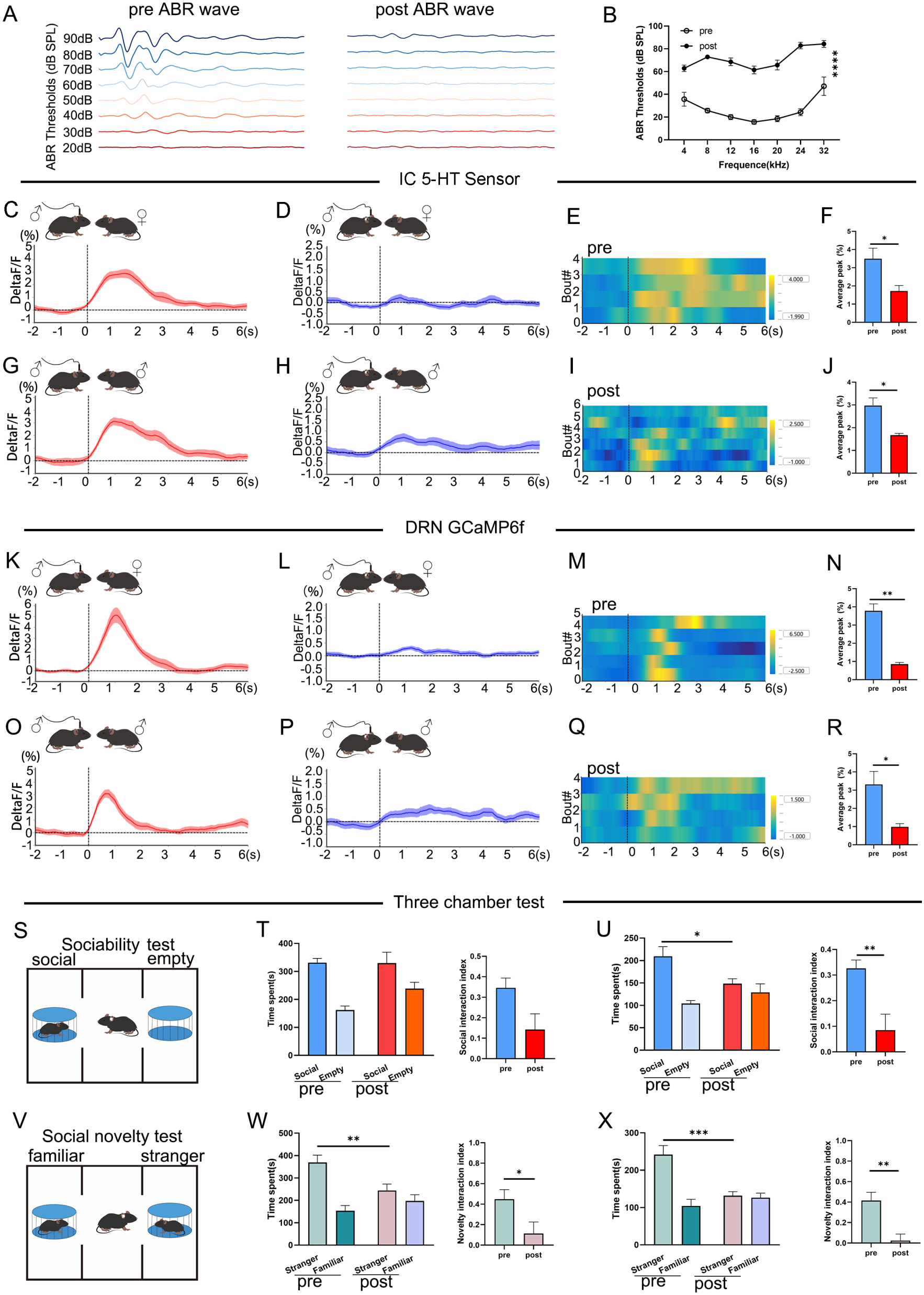
Acute auditory deprivation impairs serotonergic signaling and social behavior. (A) Representative ABR waveforms at different sound pressure levels (SPL) before (left) and after (right) ear plugging. (B) Auditory brainstem response (ABR) thresholds were significantly elevated at all tested frequencies following bilateral ear plugging. Two-way ANOVA: group, F(1,84) = 481.7, *P* < 0.0001; frequency, F(6,84) = 11.09, *P* < 0.0001; interaction, F(6,84) = 3.392, *P* = 0.0048 (*n* = 7 mice). (C-F) Fiber photometry of 5-HT release in the IC during male-female social interaction before (red) and after (blue) ear plugging. C-D) Representative peri-event traces (mean ± SEM, aligned to investigation onset) before and after plugging. E) Corresponding heatmaps of 5-HT sensor signals. F) Quantification of peak ΔF/F during interaction (paired *t*-test: t(4) = 3.018, *P* = 0.039). (G-J) Same as (C-F) for male-male interaction (paired *t*-test: t(4) = 4.046, *P* = 0.0155). K-R) Calcium activity of 5-HT^DRN→IC^ neurons during social interaction before (red) and after (blue) plugging. (K-N) Representative traces and quantification for female interaction (paired *t*-test: t(4) = 7.083, *P* = 0.0021). (O-R) Same for male interaction (paired *t*-test: t(4) = 3.154, *P* = 0.0344). (S, V) Schematic of the three-chamber social assay performed with hearing-impaired mice. (T-X) Social behavior after ear plugging. T) Chamber time during sociability test. Two-way ANOVA: group, F(1,16) = 2.548, P = 0.13; chamber, F(1,16) = 25.03, *P* = 0.0001; interaction, F(1,16) = 2.237, *P* = 0.154. Social interaction index showed a non-significant reduction (paired *t*-test: *P* = 0.054). W) Chamber time during social-novelty test. Group × chamber interaction, F(1,16) = 5.765, *P* = 0.0289; novelty index was significantly reduced (*P* = 0.0118). U, X) Time in the 5 cm stimulus zone during sociability and novelty tests, respectively; both interaction indices were significantly reduced (*P* = 0.0012 and *P* = 0.0019). All data are mean ± SEM. \**P* < 0.05, \*\**P* < 0.01, \*\*\**P* < 0.001.

During sociability tests, male mice exhibited a normal preference for the social chamber containing a female or male conspecific over the empty chamber prior to ear plugging, spending the majority of their time in the social chamber and social zone (Fig 7S,7T,7U). In contrast, following hearing deprivation, mice showed a dramatic reduction in sociability: they spent significantly less time in the chamber containing another mouse and engaged in markedly reduced social interaction with conspecifics in the social zone (Fig 7T and 7U), leading to a significant decrease in the social preference index (Fig 7T and 7U). Similarly, during social novelty preference tests, following hearing deprivation, mice showed a dramatic reduction in social novelty preference: they spent significantly less time in the chamber containing the unfamiliar mouse and engaged in markedly reduced social interaction with conspecifics in the social zone (Fig 7W and 7X), leading to a significant decrease in the social preference index compared with the pre-plugging baseline (Fig 7W and 7X). Together, these findings demonstrate that acute auditory deprivation profoundly impairs both sociability and social novelty recognition in mice.

## Discussion

The integration of sensory processing with social behavior is a cornerstone of adaptive neural function. Our study provides novel insight into a specific neural pathway: the 5-HTergic projection from the DRN to the IC (5-HT^DRN→IC^ circuit). Using viral-genetic and chemogenetic approaches combined with behaviors, we establish a causal role of this circuit in linking auditory processing to social behaviors. Our results support a model in which 5-HT^DRN→IC^ circuit acts as an integral gating mechanism for socially relevant auditory information, necessary for normal social interaction, yet not independently sufficient to generate it. Furthermore, we reveal a reciprocal interplay: acute auditory deprivation disrupts circuit function, indicating that consistent sensory input is critical for sustaining the neurochemical tone required for social engagement.

Our results show that activity in the 5-HT^DRN→IC^ circuit is tightly linked to active social investigation, not merely the presence of a social partner. This refines the existing model of contextual neuromodulation, aligning with and extending previous findings that 5-HT increases in the IC during direct social contact but not during passive exposure across a barrier (Hall et al., 2010; Lm and Ic, 2011). Rather than acting as a simple “social on” switch, this circuit is selectively recruited during the active sampling and evaluation of social cues, such as the interpretation of vocal signals in real time. This engagement pattern suggests the pathway plays a specialized role in the dynamic acquisition and salience assessment of socially relevant auditory information.

Our chemogenetic manipulations reveal an asymmetric, causal role for the 5-HT^DRN→IC^ circuit: its activity is necessary for normal social behavior but insufficient to drive social engagement independently. Inhibition of this pathway robustly reduced social investigation and novelty responses, the effect was specific to social behavior, as anxiety-like behavior and locomotion remained unchanged (Fig S3), demonstrating that the pathway acts as a permissive gate. When compromised, the processing of socially relevant auditory cues is impaired, leading to measurable behavioral deficits. Conversely, activation of this pathway did not enhance sociability, confirming that the circuit is not sufficient to generate motivation and underscoring its modulatory rather than initiatory function. We propose that 5-HT release in the IC optimizes, or “tunes” auditory processing to facilitate context-dependent responses, while core social motivation is governed by other mesolimbic and social behavior circuits. This functional asymmetry challenges a simplistic “more 5-HT, more sociability” view. Instead, it supports a model in which the pathway’s baseline, context-sensitive activity is essential for integrating sensory cues into the broader social decision-making network.

Our finding that chemogenetic silencing the 5-HT^DRN→IC^ circuit reduces socially-evoked responses in the IC provides a direct mechanistic link to the observed behavioral deficit by degrading a crucial channel of social communication. This aligns with the established role of 5-HT in sharpening neuronal selectivity in the IC (Hurley and Pollak, 2005). a mechanism we now show is essential for processing social auditory cues *in vivo*. Thus, the pathway acts to ensure high-fidelity processing of socially salient sounds in the auditory midbrain, a process that fails when the circuit is inhibited.

Our data reveal a novel bidirectional link: acute auditory deprivation impairs both 5-HT^DRN→IC^ circuit activity and social behavior. This demonstrates that while top-down modulation shapes sensory processing, bottom-up sensory input is equally vital for maintaining the circuit’s functional neurochemical state. Deprivation causes a down-regulation of the pathway required to process social sounds, creating a potential vicious cycle: reduced sensory input lowers modulatory tone, which further compromises auditory processing and exacerbates social withdrawal. This finding elucidates a mechanism for the social deficits that co-occur with sensory impairment and suggests that supporting sensory function may benefit the upstream neuromodulatory systems governing social behavior.

In summary, we establish the 5-HT^DRN→IC^ circuit as a critical neural substrate for the contextual feedback model. It is necessary for normal social behavior, gating the midbrain representation of social vocalizations during engagement. Crucially, its function depends on sensory input, revealing a novel bidirectional link between sensory experience and neuromodulatory state. This circuit provides a unified locus to investigate the co-occurring sensory and social symptoms of autism spectrum disorder (ASD), suggesting therapies may need to target both sensory processing and the modulatory systems that assign social meaning.

## Materials and Methods

### Animals

All experimental procedures were approved by the Institutional Animal Care and Use Committee (IACUC) of Anhui University. The study utilized C57BL/6J mice and Pet1-Cre and Vglut2-Cre transgenic mouse lines, all aged 8-12 weeks and weighing 18-27 g. Animals were housed in sanitized, ventilated cages under a 12-hour light/dark cycle, with ad libitum access to food and water. Ambient temperature was maintained at 22-24°C with humidity controlled at 50-55%.

### Auditory brainstem response (ABR) test

Mice were anesthetized with pentobarbital sodium prior to testing. A recording electrode was inserted subcutaneously at the vertex of the skull, a reference electrode was placed under the pinna of the tested ear, and a ground electrode was inserted subcutaneously into the contralateral thigh. Auditory thresholds were assessed using an RZ6 BioAmp Processor system (Tucker-Davis Technologies Alachua, FL, USA) at frequencies of 8, 12, 16, 20, 24, and 32 kHz. Stimuli consisted of broadband clicks (1 ms duration, 22/s) and tone bursts (with 0.5 ms rise/fall times), delivered via a calibrated loudspeaker. For each intensity level, responses to 1,024 stimulus presentations were averaged. Sound intensity was initially set at 90 dB SPL and decreased in 10 dB steps. The auditory threshold at each frequency was defined as the lowest intensity at which reproducible ABR Waves I and II could be visually identified.

### Virus injection

The viruses used in this study, including their names, titers and injection volume are listed in the Key Resources Table (Table S1, Supporting Information). Prior to surgery, mice were anesthetized with pentobarbital sodium and placed on a stereotaxic instrument. After exposing the skull, the target brain regions were localized and marked under a surgical microscope. Subsequently, the skull over each target site was then carefully thinned using a micro-drill until the meninges were visible. Viral vectors were delivered bilaterally via a Hamilton microsyringe at a rate of 30 nl/min into the IC and 50 nl/min into the DRN, respectively. The following coordinates relative to bregma was used to target the IC (AP: -4.6 mm; ML: ±1.2 mm; DV: -1.1 mm), and the DRN (AP: -4.5 mm; ML: 0.00 mm; DV: -2.7 mm). Following injection, the needle was left in place for 10 minutes to minimize backflow and ensure complete diffusion of the viral solution.

### Fiber photometry

A fiber photometry system (RWD Life Science, Model, R821, Shenzhen, China) was used to monitor the 5-HT release in the IC and the activity of 5-HT^DRN→IC^ neurons. Briefly, the device used a 470 nm laser source to excite the GRAB-5-HT sensor or GCaMP6f, while a 410 nm laser was used as an isosbestic control for motion artifacts. Fluorescence signals were acquired using RWD Multichannel Fiber Photometry Software and analyzed for fluorescence change (ΔF/F), calculated as (F–F₀)/F₀, where F₀ represents the baseline fluorescence. The recordings were conducted in a dark room to minimize the interference from ambient light. On the test day, mice were placed in their home cage for 10 min to acclimate to the experimental environment. Baseline fluorescence signals were recorded during 10 min acclimation period. Subsequently, a novel conspecific mouse was introduced, and the resident mouse was allowed to engage in social interaction for 10 minutes. During this session, a total of four to six discrete social investigation bouts were typically collected. If fewer than four social bouts were recorded, the experiment was repeated on the following day.

### Statistical Analysis

All data are presented as mean ± SEM. Statistical analysis was performed using GraphPad Prism 9 (GraphPad Software Inc., La Jolla, CA, USA). A p values < 0.05 was considered statistically significant. For multiple-group comparisons, two-way analysis of variance (two-way ANOVA) was performed, followed by Bonferroni’s post-hoc test for multiple comparisons. Comparisons between two groups were analyzed using either unpaired Student’s t-test or paired Student’s *t*-test, depending on the experimental design. Significance levels are denoted as follows: ^∗^*P* < 0.05; ^∗∗^*P* < 0.01; ^∗∗∗^*P* < 0.001; ^∗∗∗∗^*P* < 0.0001.

## Acknowledgements

The authors sincerely thanked Prof. Wei Xiong for his insightful comments. This work was supported by the National Natural Science Foundation of China (Nos. 32271059, 82071061), and Anhui Province Clinical Medicine Research and Transformation Special Project (No. 202304295107020125).

## Supporting Information

### Chemogenetics

or chemogenetic manipulation, a virus (detailed in the key information table) was microinjected into the dorsal raphe nucleus (DRN) and insular cortex (IC) three weeks prior to behavioral testing. Thirty minutes before the experiment, mice received an intraperitoneal injection of clozapine-N-oxide (CNO; 1 mg/kg).

### Three-chamber sociability test

The three-chamber sociability test is a classic experimental paradigm for assessing social behavior in animals. The apparatus consists of a rectangular box divided into three chambers, with left and right chambers each containing a circular wire cage to hold stimulus animals. One day prior to testing, all experimental animals underwent a 5-minute habituation period with free access to explore the entire apparatus. On the test day, the experimental mouse was placed in the central chamber. After a 5-minute exploration period, a stimulus mouse was randomly placed into one of the wire cages (designated as the social chamber), allowing the experimental mouse to freely explore for 10 minutes. Following completion of this first phase, a novel, unfamiliar mouse was introduced into the opposite wire cage (designated as the novel chamber) for another 10-minute exploration period. Throughout the experiment, a video tracking system (XR-Soft, Shanghai, China) automatically recorded the time spent by the experimental mouse in each chamber and corresponding interaction zones (within a 5 cm radius around the wire cages). The sociability index was calculated as:(Time spent in social zone - Time spent in empty zone) / (Time spent in social zone + Time spent in empty zone). The novelty index was calculated as:(Time spent in stranger zone - Time spent in familiar zone) / (Time spent in stranger zone + Time spent in familiar zone)

### Immunohistochemistry

Mcie were anesthetized and transcardially perfused with phosphate buffered saline (PBS) until the liver turned white, followed by 4% paraformaldehede (PFA) solution. The brain was fixed in a 4%PFA solution for another hours and then dehydrated in 30% sucrose solution for 3-7 days until the brain settled to the bottom of the centrifuge tube. The brain was prepared to a thickness of 35mm by a cryostat (RWD Life Science, ShenZhen, China). Brain slices were rinsed 3×10-minute with 0.1M PBS. Then, they were transferred to PBS solution containing 5% bovine serum albumin (BSA) and 0.5% Triton X-100 for 1 hour blocked program at 24℃.

Subsequently, brain slices were incubated with PBS solution containing primary antibodies for 24hours at 4℃. The next day, slices were rinsed 3×10-minute with PBS, followed by incubation with secondary antibodies for 1.5 hours at room temperature. Detailed information of the primary and secondary antibodies used is provided in the key Information Table. Images were acquired using a panoramictissue section imaging system (PanoBrain, Meca Scientifc, PB-ST100).

### Statistical Analysis

Data are presented as mean ± SEM. Statistical analyses were performed using GraphPad Prism 9 (GraphPad Software). Differences were considered statistically significant at *p* < 0.05. Comparisons between two groups were made using unpaired or paired Student’s t-tests, as appropriate. For comparisons across multiple groups, a two-way analysis of variance (ANOVA) was performed, followed by Bonferroni’s post hoc test.

---

**Figure S1.**
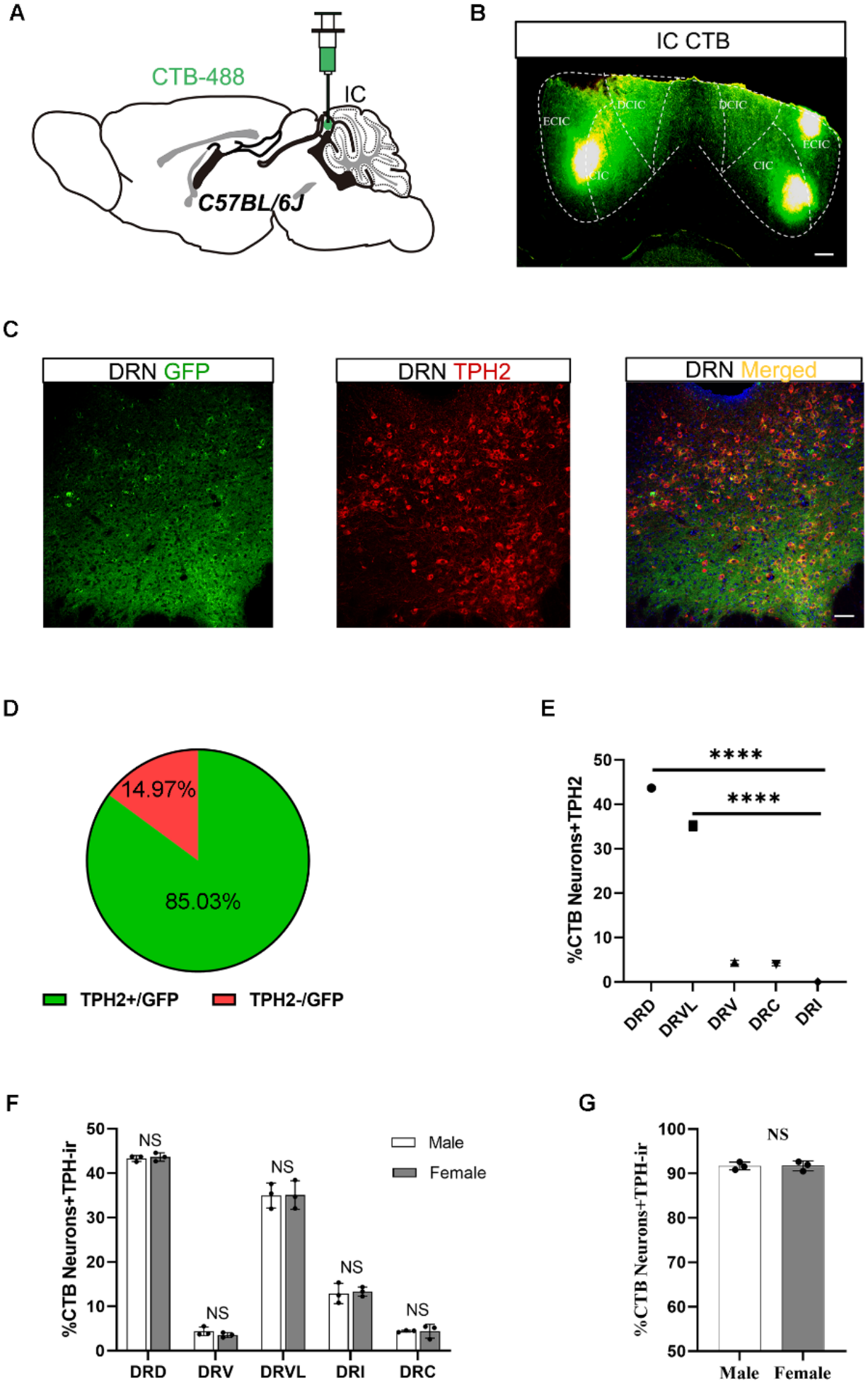
Retrograde tracing of DRN→IC projections using cholera toxin subunit B (CTB). (A) Schematic of CTB injection sites in the inferior colliculus (IC). (B) Representative fluorescence image showing CTB expression in the IC. Scale bar: 10 µm. C) Immunofluorescence images in the dorsal raphe nucleus (DRN) showing CTB-labeled neurons (green, left), TPH2⁺ serotonin neurons (red, middle), and their overlap (right). Scale bar: 100 µm. (D) Quantification shows that 85.03 % of CTB-labeled DRN neurons were TPH2⁺. (E) The proportion of TPH2⁺ neurons projecting to the IC did not differ between female and male mice. (F) No sex difference was observed in the projection pattern from DRN subregions to the IC. (G) The proportion of TPH2⁺ neurons projecting to the IC varied across DRN subregions. Data are from three female and three male C57BL/6J mice.

**Figure S2.**
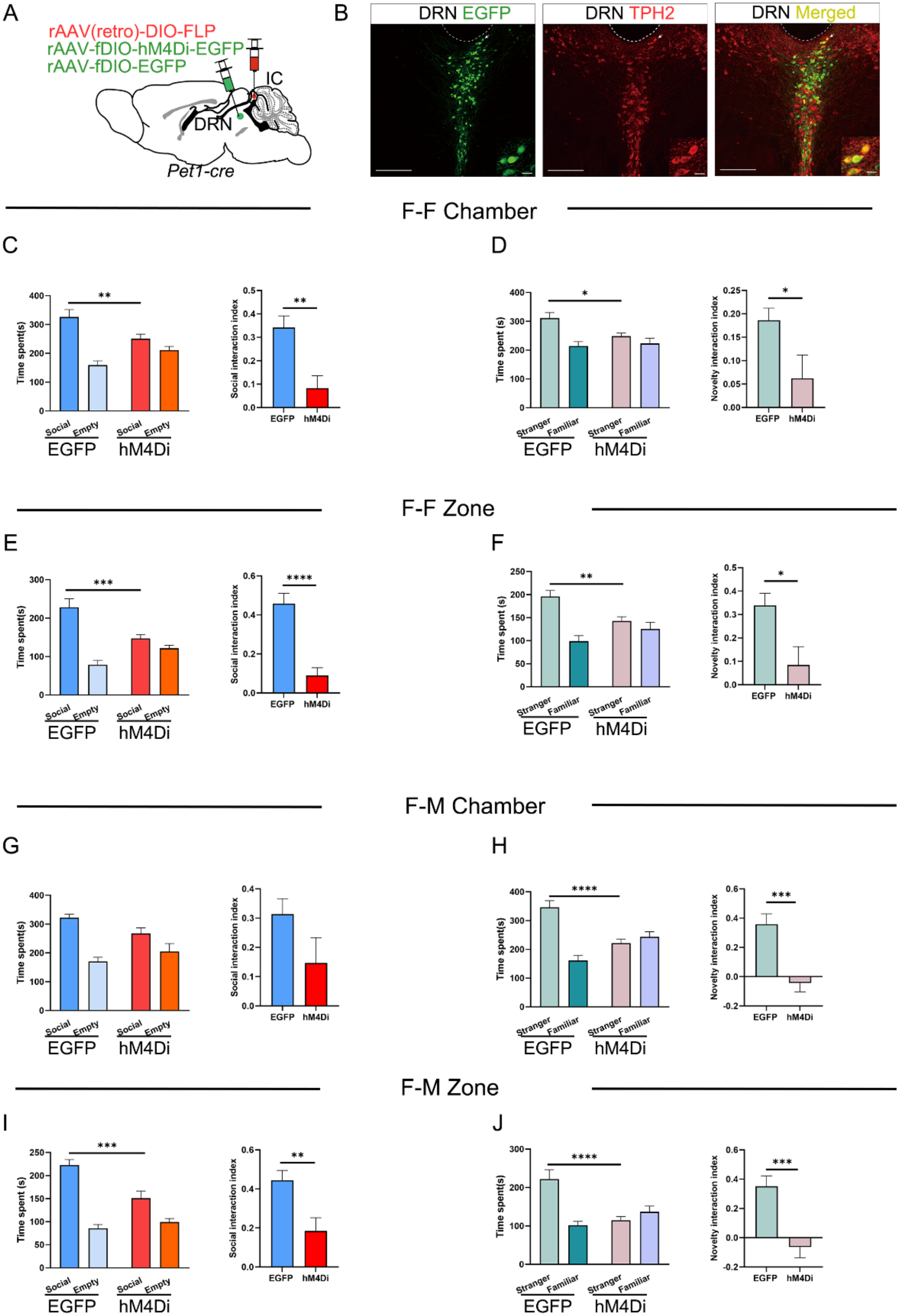
Chemogenetic inhibition of 5-HT^DRN→IC^ neurons impairs social behavior. (A) Schematic of the chemogenetic strategy. (B) Representative immunohistochemical images showing viral expression (green), TPH2⁺ neurons (red), and their colocalization (merged) in the DRN. Main panel scale bar: 200 µm; inset scale bar: 20 µm. (C–F) Social behavior tests in female mice interacting with a female stimulus mouse. (C, D) Time spent in each chamber during the social ability (C) and social novelty (D) tests, with corresponding social interaction indices (unpaired t-test: C, P = 0.0022; D, P = 0.0460). (E, F) Time spent in each interaction zone during the same tests, with interaction indices (unpaired t-test: E, P < 0.0001; F, P = 0.0162). Two-way ANOVA statistics are provided in the main text. (G–J) Parallel experiments and analyses for female mice interacting with a male stimulus mouse. Corresponding social interaction indices were as follows (unpaired t-test): G, P = 0.1259; H, P = 0.0004; I, P = 0.0071; J, P = 0.0007. Full two-way ANOVA results are detailed in the main text. For all panels: n = 10 (EGFP control group), n = 11 (hM4Di inhibition group). Data are mean ± SEM. P < 0.05, *P < 0.01, **P < 0.001, ***P < 0.0001.

**Figure S3.**
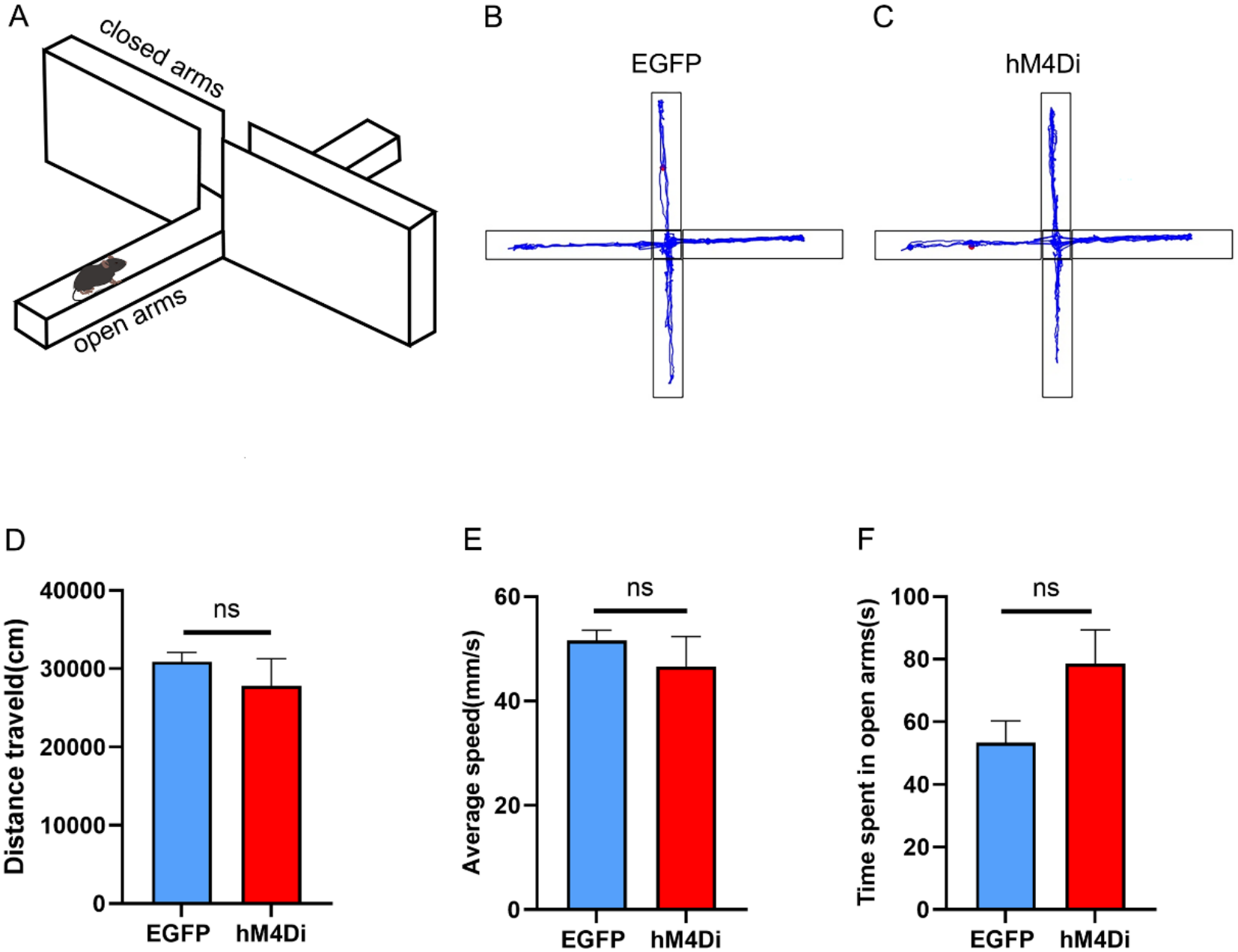
Chemogenetic inhibition of 5-HT^DRN→IC^ projections does not alter anxiety-like or general locomotor behavior. A) Schematic illustration of the elevated plus maze (EPM) test used to assess emotion-related behaviors in a representative mouse. B, C) Representative trajectory plots showing movement paths of mice expressing hM4Di (B) or EGFP control (C) during the EPM test. D) Time spent in the open arms by hM4Di and EGFP control groups (EGFP: n = 10; hM4Di: n = 11). E, F) Average speed (E) and total distance traveled (F) over the 10-minute EPM session for both groups. Data were analyzed using an unpaired *t*-test. Data are presented as mean ± SEM. NS, not significant.

**Figure S4.**
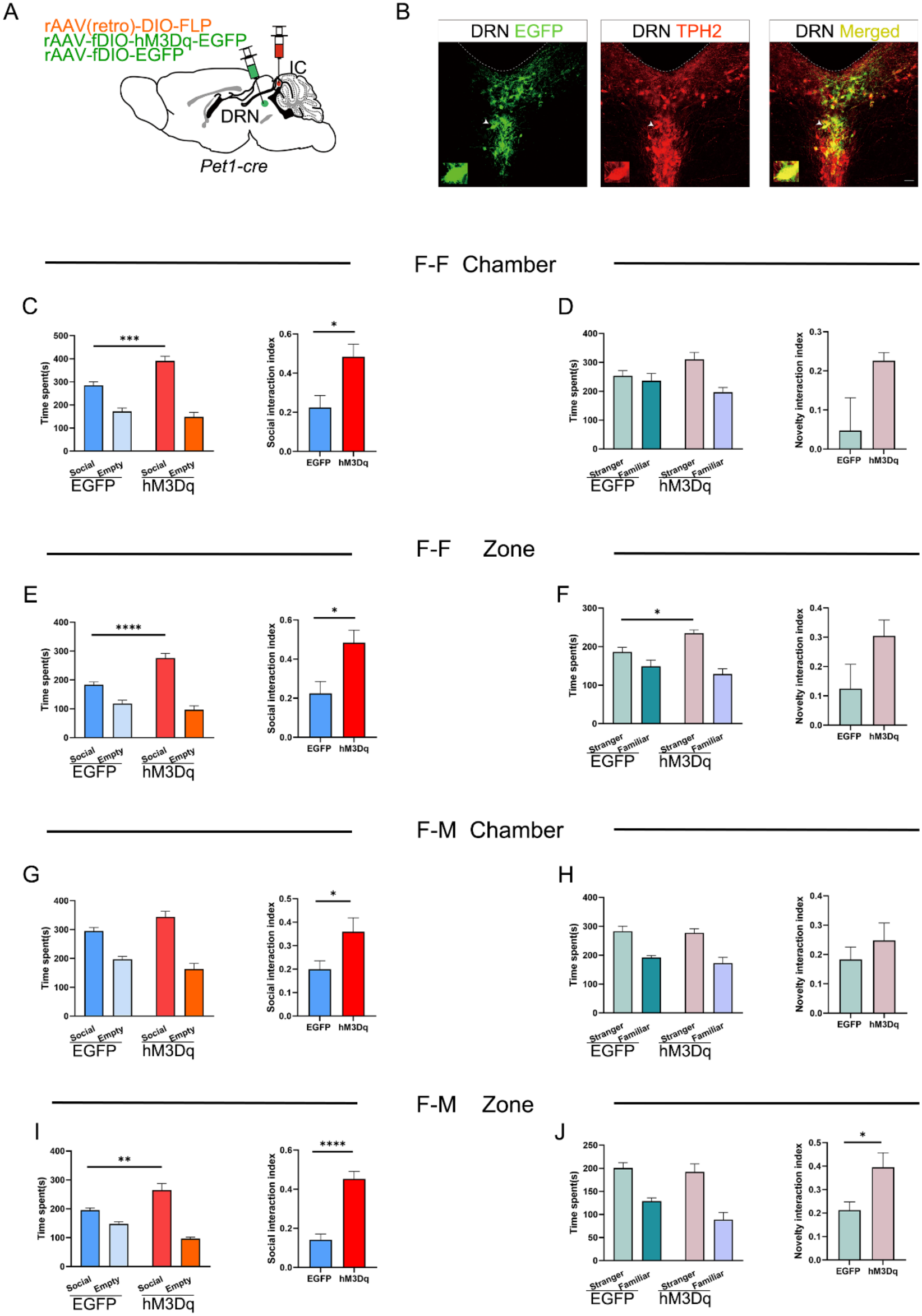
Chemogenetic activation of 5-HT^DRN→IC^ neurons does not enhance social behavior. (A) Schematic of the chemogenetic activation strategy. (B) Representative immunohistochemical images showing viral expression (green), Tph2⁺ neurons (red), and their colocalization (merged) in the DRN. Main panel scale bar: 100 µm; inset scale bar: 50 µm. (C–F) Social behavior of female mice interacting with a female stimulus mouse following chemogenetic activation. (C, D) Time spent in each chamber during the social ability (C) and social novelty (D) tests, with corresponding social interaction indices (unpaired *t*-test: C, P = 0.0434; D, P = 0.0556). (E, F) Time spent in each interaction zone during the same tests, with interaction indices (unpaired t-test: E, P = 0.0102; F, P = 0.0893). Complete two-way ANOVA statistics are provided in the main text. (G–J) Parallel experiments and analyses for female mice interacting with a male stimulus mouse. Corresponding social interaction indices were as follows (unpaired t-test): G, P = 0.0364; H, P = 0.3880; I, P < 0.0001; J, P = 0.0212. Full two-way ANOVA results are detailed in the main text. For all panels: n = 9 per group (EGFP control and hM3Dq activation). Data are mean ± SEM. P < 0.05, *P < 0.01, **P < 0.001, ***P < 0.0001.

**Figure S5.**
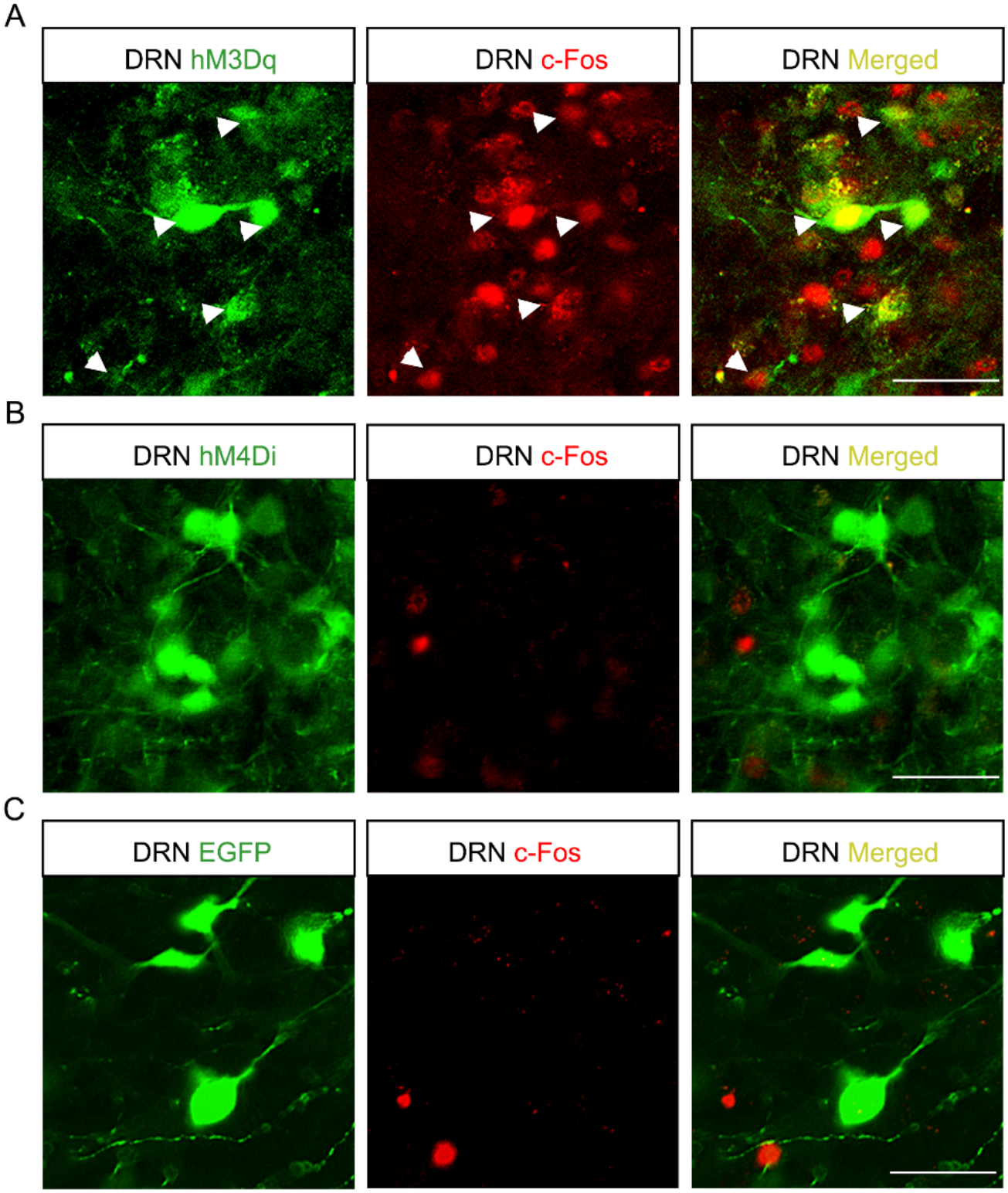
Chemogenetic modulation of the 5-HT^DRN→IC^ circuit. A) Immunohistochemical image showing expression of hM3Dq (activating DREADD), *c-fos* immunoreactivity, and their colocalization in the dorsal raphe nucleus (DRN). Inset shows a magnified view of the neuron indicated by the arrow. Scale bar: 50 μm.(B) Immunohistochemical image showing expression of hM4Di (inhibitory DREADD), *c-fos* immunoreactivity, and their colocalization in the DRN. Inset shows a magnified view of the neuron indicated by the arrow. Scale bar: 50 μm. C) Immunohistochemical image showing expression of EGFP (control virus), *c-fos* immunoreactivity, and their colocalization in the DRN. Inset shows a magnified view of the neuron indicated by the arrow. Scale bar: 50 μm.

**Table S1.** Key information table.

| **Reagent type(species) or resource** | **Designation** | **Source or reference** | **Identifiers** | **Additional information** |
|---|---|---|---|---|
| Transfected construct (human) | rAAV2/9-EF1a-DIO-EGFP-WPRE-hGH polyA | Brain VTA | PT-0795 | Titer:5.65×10<sup>12</sup>vg/mL; injection site: DRN; volume: 300nl |
| Transfected construct (human) | rAAV(retro)-EF1a-DIO-EGFP-WPRE-hGH polyA | Brain VTA | PT-0435 | Titer:5.09×10<sup>12</sup>vg/mL; injection site: IC; volume: 300 nl |
| Transfected construct (human) | CTB-488 | Brain VTA | C-22841 | Injection site: IC; volume: 300 nl |
| Transfected construct (human) | rAAV2/9-hSyn-5HT3.0-WPRE-hGh-polyA | Brain VTA | PT-4724 | Titer:2.7×10<sup>12</sup>vg/mL; Injection site: IC; volume: 300nl |
| Transfected construct (human) | rAAV2/9-hSyn-EGFP-WPRE-hGH-polyA | Brain VTA | PT-1990- | Titer:5.33×10<sup>12</sup>vg/mL; injection site: IC; volume: 300nl |
| Transfected construct (human) | rAAV(retro)-EFlα-DIO-FLP-WPRE-hGH polyA | Brain VTA | PT-0075 | Titer:5.17×10<sup>12</sup>vg/mL; injection site: IC; volume: 300nl |
| Transfected construct (human) | rAAV2/9-hSyn-fDIO-GCaMp6f-WPRE-hGH pA | Brain VTA | PT-0295 | Titer:5.0×10<sup>12</sup>vg/mL; injection site: DRN; volume: 300nl |
| Transfected construct (human) | rAAV2/9-nEF1α-fDIO-EGFP-WPRE-hGH polyA | Brain VTA | PT-0435 | Titer:5.2×10<sup>12</sup>vg/mL; injection site: DRN; volume: 300nl |
| Transfected construct (human) | rAAV2/9-nEF1α-fDIO-hM4D(Gi)-EGFP-WPRE-hGH pA | Brain VTA | PT-1059 | Titer:5.56×10<sup>12</sup>vg/mL; injection site: DRN; volume: 300nl |
| Transfected construct (human) | rAAV2/9-nEF1a-fDIO-hM3D(Gq)-EGFP-WPRE-hGH polyA | Brain VTA | PT-0160 | Titer:2.31×10<sup>12</sup>vg/mL; injection site: DRN; volume: 300nl |
| Transfected construct (human) | rAAV-CaMKIIa-GCaMp6f-WPRE-hGH pA | Brain VTA | PT-0119 | Titer:5.56×10<sup>12</sup>vg/mL; injection site: DRN; volume: 300nl |
| Transfected construct (human) | AAV2/1-hSyn-Flpo-WPRE-pA | taitool | S0271-1 | Titer:1.56×10<sup>13</sup>vg/mL; injection site: DRN, volume: 150nl |
| Transfected construct (human) | AAV2/9-hSyn-Con/Fon-hM4D(Gi)-mCherry-WPRE-pA | taitool | S1395-9 | Titer: 1.35× 10<sup>13</sup>vg/mL; injection site: IC volume: 300nl |
| Transfected construct (human) | AAV2/9-mPet-1:promoter-iCre-WPRE-pA | taitool | S0704-9 | Titer: 2.53× 10<sup>13</sup>vg/mL; injection site: IC, volume: 300nl |
| Chemical compound, drug | CNO | Brain VTA | CNO-04-250825 | 1mg/kg. i.p. |
| Antibody | Anti-TPH2 (goat polyclonal antibody) | Abcam | ab121013 | IF(1/300) |
| Antibody | 5-HT (Serotonin) Transporter Antibody (rabbit polyclonal antibody) | ImmunoStar | 243300 | IF(1/1000) |
| Antibody | Donkey Anti-Goat IgG ( Alexa Fluor 594) | Abbkine | A24231 | IF(1/500) |
| Antibody | Donkey Anti-rabbit IgG( Alexa Fluor 488) | Abbkine | A24221 | IF(1/500) |

